# First detections and genomic characterisation of H5N1 high pathogenicity avian influenza virus clade 2.3.4.4b in New Zealand wildlife

**DOI:** 10.64898/2026.12.08.771722

**Authors:** Andrew D. Wilson, Stefan D. M. Maday, Mark Bestbier, Yee Syuen Low, Ruy Jauregui, Edna Gias, Ryan M. Powell, Helen Johnston, Alvey J. Little, Harriett Feek, Harry S. Taylor, Della Orr, Baukje Lenting, Wlodek L. Stanislawek, Richard J. Hall, Angela W. Steyn, Anastasia Chernyavtseva, Wen Jiun Lee, Kirsten Anderson, Shanna Rose, Megan Jolly, Jemma L. Geoghegan, Matthew J. Neave, Kelly Buckle, Maryna Sokolova, Wendy McDonald, Maxine Reed

## Abstract

High pathogenicity avian influenza (HPAI) virus H5N1 clade 2.3.4.4b has emerged as a significant threat to wildlife globally and has spread extensively through Antarctica, subantarctic ecosystems, and, more recently, Australia. New Zealand hosts globally important populations of seabirds and other native avifauna considered highly vulnerable to the impacts of HPAI, however, until recently, the country had remained free of H5N1 HPAI. Here, we describe the first three confirmed detections of H5N1 HPAI clade 2.3.4.4b in New Zealand, identified in a subantarctic skua (*Stercorarius antarcticus lonnbergi*), an Australasian harrier (*Circus approximans*), and a northern giant petrel (*Macronectes halli*) from the southern region of the North Island. Infection was confirmed by real-time reverse transcription PCR and viral whole genome sequencing. Near-complete genomes were recovered from the subantarctic skua and Australasian harrier cases, while a partial genome sequence recovered from the northern giant petrel case was sufficient to confirm classification as H5N1 HPAI clade 2.3.4.4b. Phylogenetic analyses placed the New Zealand viruses within the contemporary Southern Ocean lineage of H5N1 HPAI clade 2.3.4.4b viruses, and demonstrated close genetic relationships with recent detections in Australia and Heard Island. There was no genomic evidence of reassortment with endemic avian influenza viruses in New Zealand. These cases represent the first confirmed detections of H5N1 HPAI clade 2.3.4.4b in New Zealand and establish an important genomic baseline for future surveillance activities. Continued wildlife monitoring and rapid genomic characterisation will be critical for understanding transmission pathways, assessing risks to New Zealand’s unique native wildlife, and informing ongoing biosecurity preparedness and response efforts.

## Introduction

High pathogenicity avian influenza (HPAI) viruses of the A/goose/Guangdong/1/1996 H5 lineage have emerged as pathogens of global significance for animal health, wildlife conservation, industry and trade, and, increasingly for public health ^1, 2^. Since their initial emergence in poultry in Asia, H5 HPAI viruses have diversified into multiple genetic clades and have spread across Africa, Europe, North America, South America, and Oceania through a combination of poultry-associated movements and the migration of wild birds ^3–5^. The emergence of H5N1 clade 2.3.4.4b viruses in 2013 marked the beginning of an unprecedented global panzootic that has resulted in extensive mortality among wild birds, outbreaks in domestic poultry, and spillover infections into a wide range of mammalian species and has become the globally dominant HPAI lineage since 2020-2021 ^6, 7^. Unlike previous HPAI epidemics, the current panzootic has been characterised by sustained circulation in wild bird populations and long-distance transmission across major migratory flyways, facilitating repeated incursions into previously unaffected geographic regions ^8–10^.

The ecological consequences of H5N1 HPAI clade 2.3.4.4b have been particularly severe across a range of wildlife species, including seabirds, waterfowl, birds of prey and scavengers, and marine mammals. Large-scale mortality events have been reported across Europe, North and South America, Antarctica, and subantarctic regions, affecting numerous species of conservation concern ^9, 11–14^. Colonially breeding seabirds appear especially vulnerable due to their dense aggregations, broad geographic movements, and opportunities for interspecies transmission ^15, 16^. The continued expansion of H5N1 HPAI into Southern Ocean ecosystems, including Australia and its subantarctic territories, has raised substantial concern regarding the potential impacts on isolated wildlife populations in New Zealand that have had no exposure to H5N1 HPAI ^17, 18^.

Until recently, Australasia represented one of the few remaining regions free from H5N1 HPAI clade 2.3.4.4b. However, the detection of the virus in Antarctic and subantarctic wildlife, followed by its emergence in Australia in June 2026, demonstrated the continued eastward expansion of the panzootic and highlighted the increasing likelihood of virus introduction into neighbouring regions ^17, 18^. Genomic investigations have shown that contemporary Southern Hemisphere viruses form a distinct Southern Ocean-associated lineage linked to virus movement among Antarctic, subantarctic, and Australasian bird populations ^17^. This lineage likely originated following the introduction of genotype B3.2 into Antarctica, where sustained circulation and local evolution led to the emergence of multiple Antarctic-derived clades that now circulate throughout Southern Ocean seabird populations ^19^. These findings have intensified concerns regarding the potential incursion of H5N1 HPAI into New Zealand through pelagic and migratory seabirds, vagrant species, and other wildlife-associated pathways.

New Zealand occupies a unique position within the global ecology of avian influenza viruses. The country supports internationally significant populations of endemic and migratory seabirds, including numerous threatened species ^20^. Many of these species breed on remote offshore islands or occupy coastal ecosystems where disease surveillance is inherently challenging ^21^. Although low pathogenicity avian influenza viruses are known to circulate within New Zealand wild bird populations and exhibit evidence of long-term local evolution and reassortment, H5N1 HPAI had not previously been detected within the country ^22–24^. Consequently, the arrival of H5N1 HPAI to New Zealand represents a significant threat to wildlife conservation, ecosystem health, and national biosecurity.

In anticipation of a potential incursion, New Zealand implemented enhanced surveillance, diagnostic preparedness, and genomic sequencing capability to support early detection and characterisation of H5N1 HPAI ^25^. Rapid identification of infected animals, combined with genome sequencing and evolutionary analyses, provides critical information for determining virus origin, assessing transmission routes, identifying genetic markers of biological significance, and informing ongoing biosecurity responses ^24, 26–28^. Such approaches have become an integral component of HPAI investigations worldwide and provide important insights into the epidemiology and evolution of emerging virus incursions.

Here, we describe the first confirmed detections of H5N1 HPAI clade 2.3.4.4b in New Zealand wildlife, identified in a subantarctic skua (*Stercorarius antarcticus lonnbergi*), an Australasian harrier (*Circus approximans*), and a northern giant petrel (*Macronectes halli*) recovered from the Wellington and Wairarapa regions during July and August 2026. We present molecular, pathological, virological, and genomic characterisation of these cases and investigate their evolutionary origins using phylogenetic analyses. These findings provide the first evidence of H5N1 HPAI clade 2.3.4.4b incursion into New Zealand, establish a genomic baseline for future surveillance activities, and contribute to understanding the spread of the ongoing global panzootic into Southern Hemisphere wildlife populations.

## Materials and Methods

### Sample collection

Three wild bird cases investigated between July and August 2026 were included in this study. Cases were identified through passive and targeted wildlife surveillance, reported through to the New Zealand Ministry for Primary Industries (MPI) Exotic Pest and Disease hotline, and selected for follow-up investigation and sampling following assessment by disease incursion investigators. These comprised a subantarctic skua (*Stercorarius antarcticus lonnbergi*) recovered from Petone Beach, Wellington, an Australasian harrier (*Circus approximans*) recovered near Carterton, Wairarapa, and a northern giant petrel (*Macronectes halli*) recovered from Cape Palliser, Wairarapa. Oropharyngeal and cloacal swabs were collected in DNA/RNA Shield (Zymo Research, CA, USA) and submitted to the MPI Animal Health Laboratory for diagnostic testing. Carcasses were subsequently submitted to the MPI Animal Health Laboratory for pathological examination and additional testing where available. Due to advanced autolysis, tissue samples were not collected from the northern giant petrel.

### Real-time reverse transcription PCR

Nucleic acid was extracted from samples using the MagMAX™ CORE Nucleic Acid Purification Kit (Thermo Fisher Scientific, MA, USA) on a KingFisher Flex benchtop automated extraction instrument (Thermo Fisher Scientific). Real-time reverse transcription PCR (qRT-PCR) was performed using the SuperScript™ III Platinum™ One-Step qRT-PCR Kit (Thermo Fisher Scientific) and a CFX Opus 96 Real-Time PCR System thermal cycler (Bio-Rad, CA, USA). The reaction mix proportions and the cycling conditions followed the manufacturer’s recommendations. The extracted samples were tested using an influenza A matrix (M) gene qRT-PCR ^29^. Samples that returned positive results using the influenza A M gene assay were subsequently tested using an influenza A pan-H5-specific qRT-PCR ^30^. The primer and probe sequences for these assays are presented in Table 1.

**Table 1.**
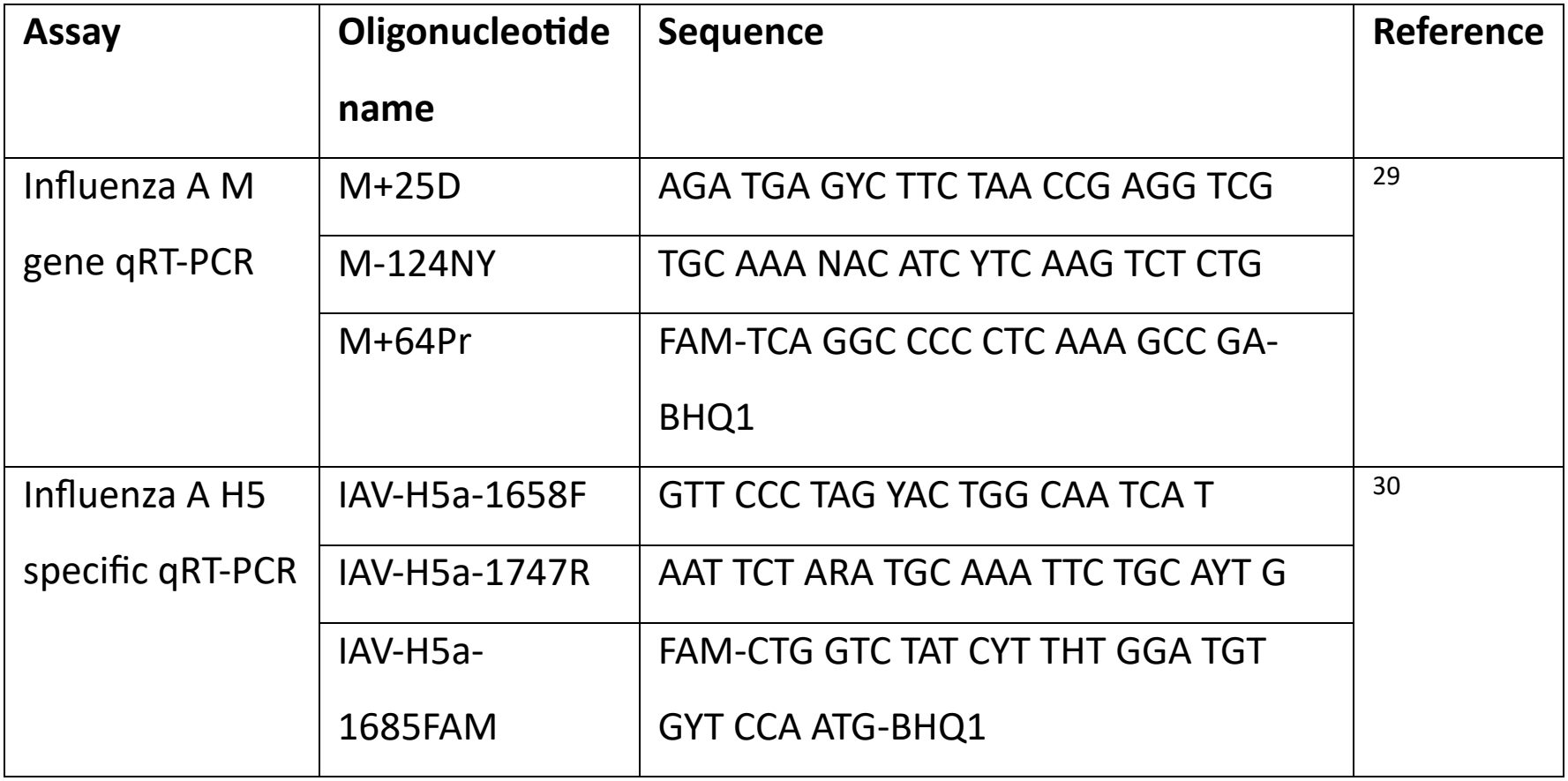
Oligonucleotide sequences used for real-time reverse transcription PCR assays.

Samples were considered positive when the quantification cycle (C_q_) value was lower than 40. C_q_ values between 40 and 45 were considered indeterminate, and C_q_ values over 45 were considered negative.

### Whole genome sequencing

Avian influenza virus (AIV)-specific whole genome amplification was performed on all samples using a multi-segment reverse transcription PCR (mRT-PCR) approach with primers listed in Table 2, targeting conserved regions across all eight AIV genome segments ^31, 32^. Thermal cycling conditions and reaction volumes for mRT-PCRs were performed as previously described in Low et al., 2025 ^33^. Amplified cDNA products were purified using ExoSAP-IT™ Express PCR Product Cleanup reagent (Thermo Fisher Scientific) and quantified using the Invitrogen™ Qubit™ 1x dsDNA High Sensitivity Assay Kit (Thermo Fisher Scientific). Purified amplicons were normalised prior to library preparation with the Oxford Nanopore Technologies (ONT) Rapid Barcoding Kit 24 V14 (SQK-RBK114.24; ONT, London, UK). Barcoded libraries were pooled and loaded onto a R10.4.1 MinION flow cell (ONT), then sequenced on either a GridION or Mk1D device (ONT) for up to 18 hours using MinKNOW version 26.01.15. Basecalling was performed using Dorado (v7.13.6) with the high-accuracy basecalling model.

**Table 2.**
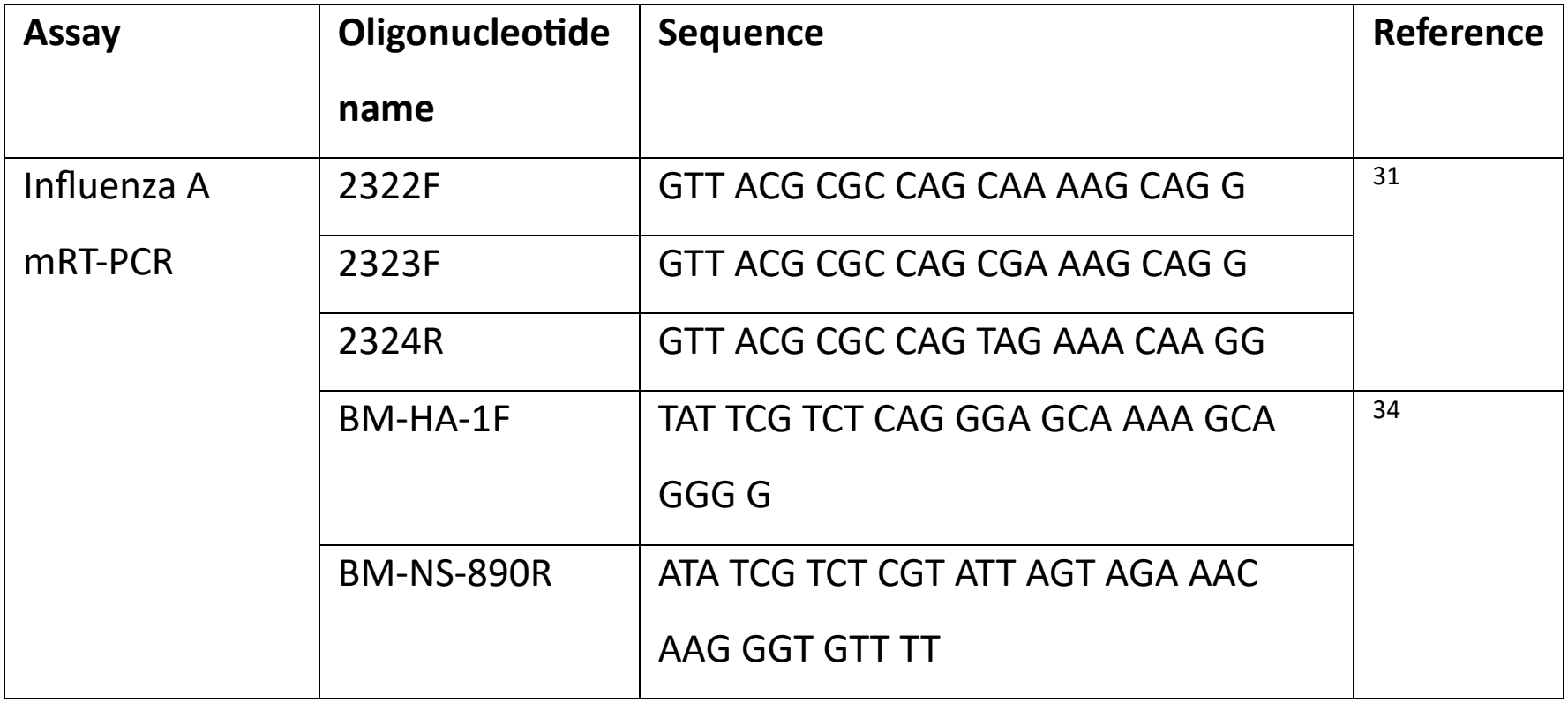
Oligonucleotide sequences used for multi-segment reverse transcription PCR.

Viral subtype was called using Flui, an automated real-time AIV subtyping pipeline, developed in-house (https://github.com/dragonfly-science/flui) ^33^. Viral subtypes were confirmed by mapping reads to a non-redundant set of avian influenza viral genome sequences obtained from the Global Initiative on Sharing All Influenza Data (GISAID), using Minimap2 v2.29 in Geneious Prime v2025.1.3 (https://www.geneious.com) ^35^. Mean depth of coverage for each segment exceeded our in-house minimum value of 30x. Viral pathogenicity was assigned by performing haemagglutinin (HA) cleavage site analysis and referring to the OFFLU Influenza A cleavage site analysis guidelines ^36^. For complete genomes, viral genotypes were assigned upon submission to GISAID using GenoFLU. Variant analysis was performed using FluSurver in GISAID.

### Phylogenetic analysis

Haemagglutinin (HA) sequences generated in this study were analysed alongside representative H5N1 clade 2.3.4.4b HA sequences obtained from GISAID. The reference dataset was compiled to include viruses associated with the contemporary Southern Ocean epizootic, including detections from Antarctica, subantarctic islands, and Australia to provide phylogenetic context. Sequences were inspected for quality, trimmed to a common length where required, and aligned using MAFFT v7.49 within Geneious Prime v2025.1.3 ^37^. The final HA alignment included 170 sequences, including the three HA sequences generated in this study. Phylogenetic reconstruction was performed using BEAST v2.7.7 ^38^. The most appropriate nucleotide substitution model was evaluated in MEGA12 and the Hasegawa-Kishino-Yano (HKY) model was selected for downstream analyses ^39^. A coalescent Bayesian skyline tree prior and strict molecular clock were applied. Markov chain Monte Carlo (MCMC) analyses were run for 250 million iterations with parameters logged every 1,000 iterations. The first 10% of states were discarded as burn-in prior to summarisation of posterior estimates. Convergence of MCMC chains and parameter mixing were assessed using Tracer v1.7.1 ^40^. Effective sample size (ESS) values exceeded 200 for all estimated parameters. Maximum clade credibility trees were generated using TreeAnnotator v1.10 and visualised in RStudio v4.3.2 using the ape v5.7-1, ggtree v3.8.0 and ggplot2 v4.0.3 packages ^38, 41–43^. Geographical projections were produced using the maps v3.4.3 and mapproj v1.1.12 packages. The resulting geographic projection illustrated a hypothesized pathway of viral movement into New Zealand inferred from phylogenetic analyses and the ecology of migratory seabird hosts, rather than by ancestral state reconstruction.

### Avian DNA metabarcoding

To investigate potential dietary sources of infection, avian DNA metabarcoding targeting the mitochondrial cytochrome c oxidase subunit I (COI) gene was performed on nucleic acid extracted from the Australasian harrier cloacal swab ^44^. A 648 bp region of the COI gene was amplified in duplicate using primers AWCF1 and AWCR6, with thermal cycling performed according to Lijtmaer et al., 2012 ^45, 46^. PCR products were purified using ExoSAP-IT™ Express PCR Product Cleanup reagent (Thermo Fisher Scientific) and prepared for sequencing in duplicate using the Rapid Barcoding Kit 24 V14 (SQK-RBK114.24, ONT) according to the manufacturer’s instructions. Barcoded libraries were pooled and sequenced on a R10.4.1 MinION flow cell using a Mk1D device (ONT) for 8 hours with MinKNOW v26.01.15. Basecalling was performed using Dorado v7.13.6 with the high-accuracy basecalling model. Raw reads were trimmed using BBDuk v38.84 ^47^. Host sequences were filtered out by mapping trimmed ONT reads, using Minimap2 v2.29, to a *Circus approximans* COI reference sequence (GenBank ID: MK262025.1) ^35^. Unmapped reads were then mapped to a manually curated COI database, sourced from avian COI sequences submitted to the Barcode of Life Data Systems (BOLD) database. Top sequence hits, where coverage was greater than 90% and mean depth was greater than 30x, were then selected as reference sequences for re-mapping of *C. approximans* filtered reads in order to identify potential ingested organisms.

### Histopathology examination

Postmortem examination was conducted on the subantarctic skua and Australasian harrier. From the subantarctic skua, representative samples were obtained of the brain, eye, heart, skeletal muscles, trachea, lungs, oesophagus, crop, proventriculus, gizzard, pancreas, small and large intestine, bursa and cloaca, spleen, liver, kidneys, thyroid glands, adrenal glands and ovary. Additional cloacal and oropharyngeal swabs were taken in avian transport medium for virus isolation (Fort Richard Laboratories, Auckland, New Zealand). From the Australasian harrier, sections of the thyroid glands, liver, lung, spleen, brain, heart, kidney, intestinal tract, pancreas, trachea, crop, oesophagus, proventriculus, gizzard, skeletal muscle and ovary were taken. Tissue samples were fixed in 10% neutral buffered formalin, and cassettes were sent to the Pathobiology Group, Tāwharau Ora School of Veterinary Science, Massey University, Palmerston North, New Zealand for processing, paraffin embedding, sectioning, and staining with haematoxylin and eosin (H&E). Histological sections were examined by light microscopy using an Olympus BX43 microscope (Evident Australia PTY LTD, NSW, Australia).

### Virus isolation and haemagglutination

Subantarctic skua tissue samples underwent virus isolation in embryonated eggs (n = 8, brain, liver, eye, lung, spleen, kidney, small and large intestine, and caecal tonsil). Tissues were homogenized and diluted to 10% (v/v) in avian transport medium (Fort Richard Laboratories) supplemented with 10,000 U/mL penicillin, 10 mg/mL streptomycin, 250 μg/mL gentamycin, 5,000 U/mL myostatin, and 1% bovine serum albumin in phosphate-buffered saline (PBS; pH 7.4). Aliquots were retained for molecular testing. Virus isolation was performed by inoculating 200 ?L of each sample homogenate into the allantoic cavity of three 10-day-old specific-pathogen-free (SPF) embryonated chicken eggs (Australian SPF Services, Melbourne, Australia). Inoculated eggs were incubated at 37°C for up to 72 h and candled daily. Following embryo mortality, eggs were chilled overnight at 4°C and allantoic fluid was harvested and stored at −80°C. Allantoic fluid harvested from first- and second-passage eggs was tested for influenza A virus and H5 subtype by qRT-PCR as previously described. Hemagglutination (HA) activity was assessed using a standard two-fold serial dilution assay with chicken red blood cells (PVS Labs Ltd, Auckland, New Zealand).

## Results

### Clinical presentation

Between July and August 2026, H5N1 HPAI clade 2.3.4.4b was detected in three wild birds from the Wellington and Wairarapa regions of New Zealand. These comprised a subantarctic skua recovered from Petone Beach, Wellington, an Australasian harrier recovered near Carterton, Wairarapa, and a northern giant petrel recovered from Cape Palliser, Wairarapa (Figure 1A). On 10^th^ July 2026, a subantarctic skua was observed on Petone Beach exhibiting generalised weakness and was transferred to Te Kōhanga The Nest, Wellington Zoo, for further assessment and care. Clinical examination identified severe emaciation and dehydration. Oropharyngeal and cloacal swabs were submitted to the MPI Animal Health Laboratory for diagnostic testing. Following laboratory confirmation of H5N1 HPAI infection, the bird was humanely euthanised, and submitted for further investigation (Figure 1B). On 8^th^ July 2026, an Australasian harrier was recovered near Carterton, Wairarapa. Upon presentation to Wildbase Hospital, Massey University, the bird was observed to have depressed mentation and in fair body condition. Physical examination revealed superficial abrasions of the cere and carpi, a left-sided head tilt, pain on palpation of the caudal skull and left cervical region, a partially detached retina of the left eye, mild swelling of the left pedal joint, reflex extension of the hindlimbs on stimulation, bradycardia, and urate accumulation around the vent. Oropharyngeal and cloacal swabs were submitted to the MPI Animal Health Laboratory for diagnostic testing. Owing to its clinical condition and associated welfare concerns, the bird was humanely euthanised and subsequently submitted to the MPI Animal Health Laboratory for further diagnostic investigation (Figure 1C). On 18^th^ August 2026, a northern giant petrel carcass was recovered on a remote beach near Cape Palliser, Wairarapa, and was subsequently submitted to the MPI Animal Health Laboratory for diagnostic investigation. The carcass was in an advanced state of decomposition, preventing collection of tissue samples for pathological examination, and diagnostic testing was therefore limited to oropharyngeal, tracheal, and cloacal swab samples (Figure 1D).

**Figure 1.**
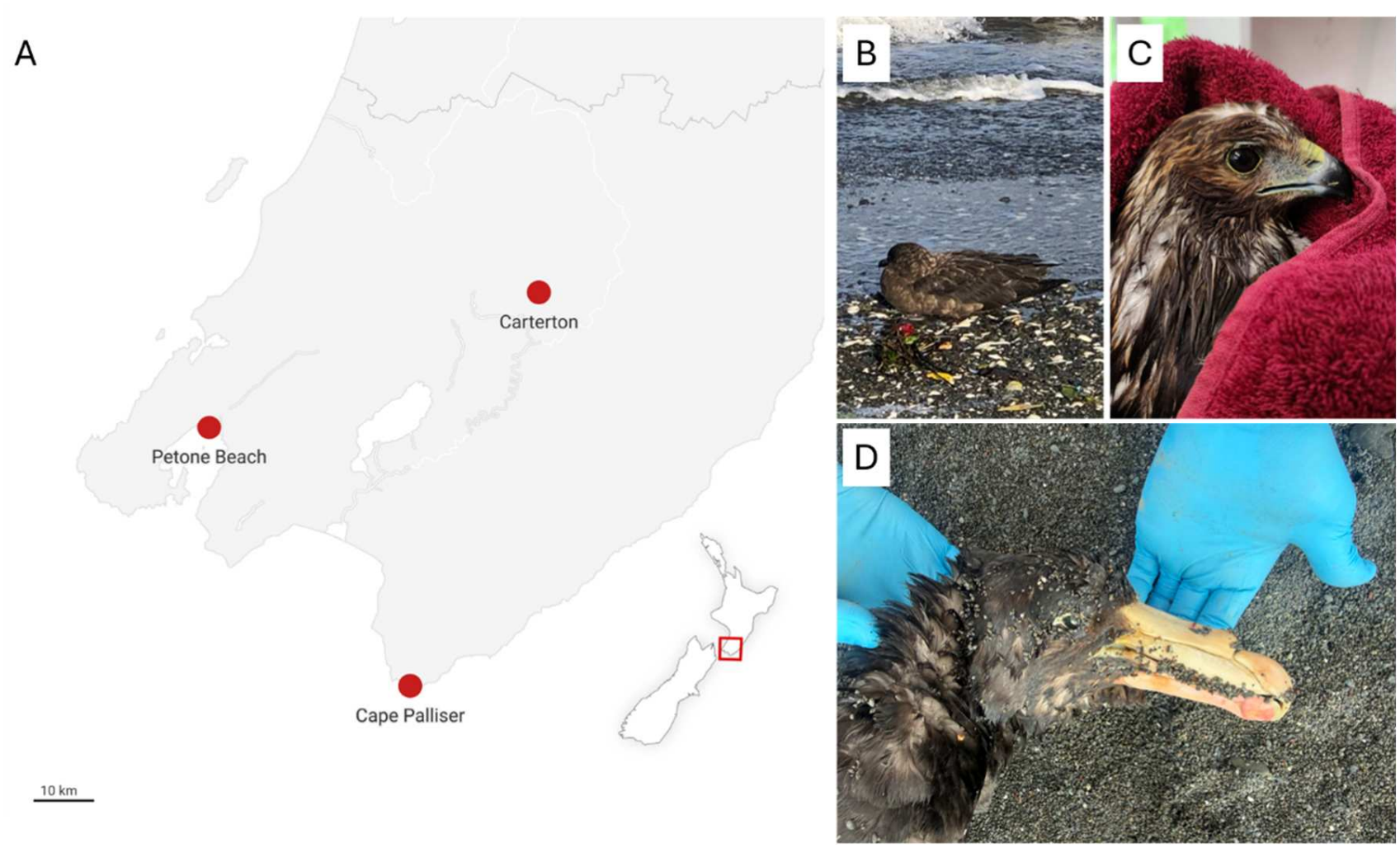
(A) Geographic locations of the first three confirmed detections of H5N1 HPAI clade 2.3.4.4b in New Zealand wildlife. Red markers indicate detection sites. **(B)** Subantarctic skua (*Stercorarius antarcticus lonnbergi*) found on Petone Beach, Wellington. **(C)** Australasian harrier (*Circus approximans*) found in Carterton, Wairarapa. **(D)** Northern giant petrel (*Macronectes halli*) recovered from Cape Palliser, Wairarapa. All three cases were confirmed as H5N1 HPAI clade 2.3.4.4b infections. Photos B and C: Anonymous, Photo D: Department of Conservation.

### Molecular, genomic, and phylogenetic characterisation

Influenza A matrix (M) gene and H5−specific real−time RT−PCR assays generated positive results from all three cases (Table 3). Across all sampling events, influenza A M−gene Cq values ranged from 23.63 to 32.01, while H5−specific assay Cq values ranged from 27.22 to 34.98. The Australasian harrier yielded the lowest Cq values, consistent with comparatively high viral RNA abundance, whereas the subantarctic skua and northern giant petrel samples produced higher Cq values indicative of lower viral loads. Positive influenza A and H5−specific results were obtained from all available swab types, providing consistent molecular evidence of H5 avian influenza virus infection across all three cases.

**Table 3.** Real-time reverse transcription PCR (qRT-PCR) results for the first three detections of H5N1 high pathogenicity avian influenza (HPAI) clade 2.3.4.4b in New Zealand wildlife.

| **Case** | **Sample** | **Influenza A Cq** | **H5-specific Cq** |
|---|---|---|---|
| Subantarctic skua | Oropharyngeal Swab | 28.50 | 31.47 |
|  | Cloacal Swab | 32.01 | 34.98 |
| Australasian harrier | Oropharyngeal Swab | 23.63 | 27.22 |
|  | Cloacal Swab | 27.40 | 31.23 |
| Northern giant petrel | Oropharyngeal Swab | 30.01 | 32.88 |
|  | Tracheal Swab | 30.99 | 33.67 |
|  | Cloacal Swab | 29.43 | 31.93 |

Whole genome sequencing was subsequently performed on all positive samples to determine viral subtype, pathotype, genotype, and evolutionary relationships. Haemagglutinin (HA) cleavage-site analysis identified the polybasic motif PLREKRRKR/GLF in all three detections, confirming classification as H5N1 HPAI clade 2.3.4.4b. The near-complete genomes recovered from the subantarctic skua and Australasian harrier were assigned to genotype B3.2 (GenoFLU), linking them to the contemporary Southern Ocean lineage circulating across Antarctica, subantarctic islands including Heard Island, and Australia.

Variant analysis identified few amino acid substitutions with predicted phenotypic significance. The subantarctic skua and Australasian harrier viruses both possessed HA N193K (H3 numbering), a substitution associated with antigenic drift in H5 viruses, while the Australasian harrier virus additionally carried PB2 D567G, a rare substitution predicted to influence host specificity. Notably, none of the viruses contained recognised markers of mammalian adaptation, including PB2 E627K and PB2 D701N, and no mutations associated with reduced susceptibility to neuraminidase inhibitors or other clinically relevant influenza antivirals were detected. Overall, the mutational profiles were consistent with those of contemporary circulating clade 2.3.4.4b viruses and provided no genomic evidence of adaptation following introduction into New Zealand wildlife.

Gene segment analyses demonstrated concordant placement of all available genome segments within the Southern Ocean H5N1 HPAI clade 2.3.4.4b lineage, with closest sequence matches predominantly derived from viruses detected in Australia and Heard Island (Supplementary Table 1). No segment showed evidence of reassortment with endemic New Zealand avian influenza virus lineages. Together, the genotype assignments and gene segment analysis indicate introduction of intact H5N1 HPAI clade 2.3.4.4b genotype B3.2 genome constellations into New Zealand rather than reassortant viruses generated following local circulation. Due to incomplete genome recovery, segment-level analyses for the northern giant petrel were limited to partial HA and NA sequences.

Phylogenetic analysis of the HA gene placed all three New Zealand viruses within the contemporary Southern Ocean lineage of H5N1 HPAI clade 2.3.4.4b (Figure 2A). All New Zealand viruses clustered among contemporaneous viruses detected in Australia and subantarctic islands, including Heard Island, and did not form a distinct New Zealand-specific clade. The closest genetic relatives of the New Zealand viruses were identified among viruses recovered from Australia and other Southern Ocean locations. Geographic projection of representative detections demonstrated the broad distribution of closely related viruses across Antarctica, subantarctic islands, Australia, and New Zealand (Figure 2B). Collectively, these findings indicate that the New Zealand detections form part of a broader Southern Ocean transmission network and are consistent with recent introduction from this contemporary lineage rather than prolonged local circulation.

**Figure 2.**
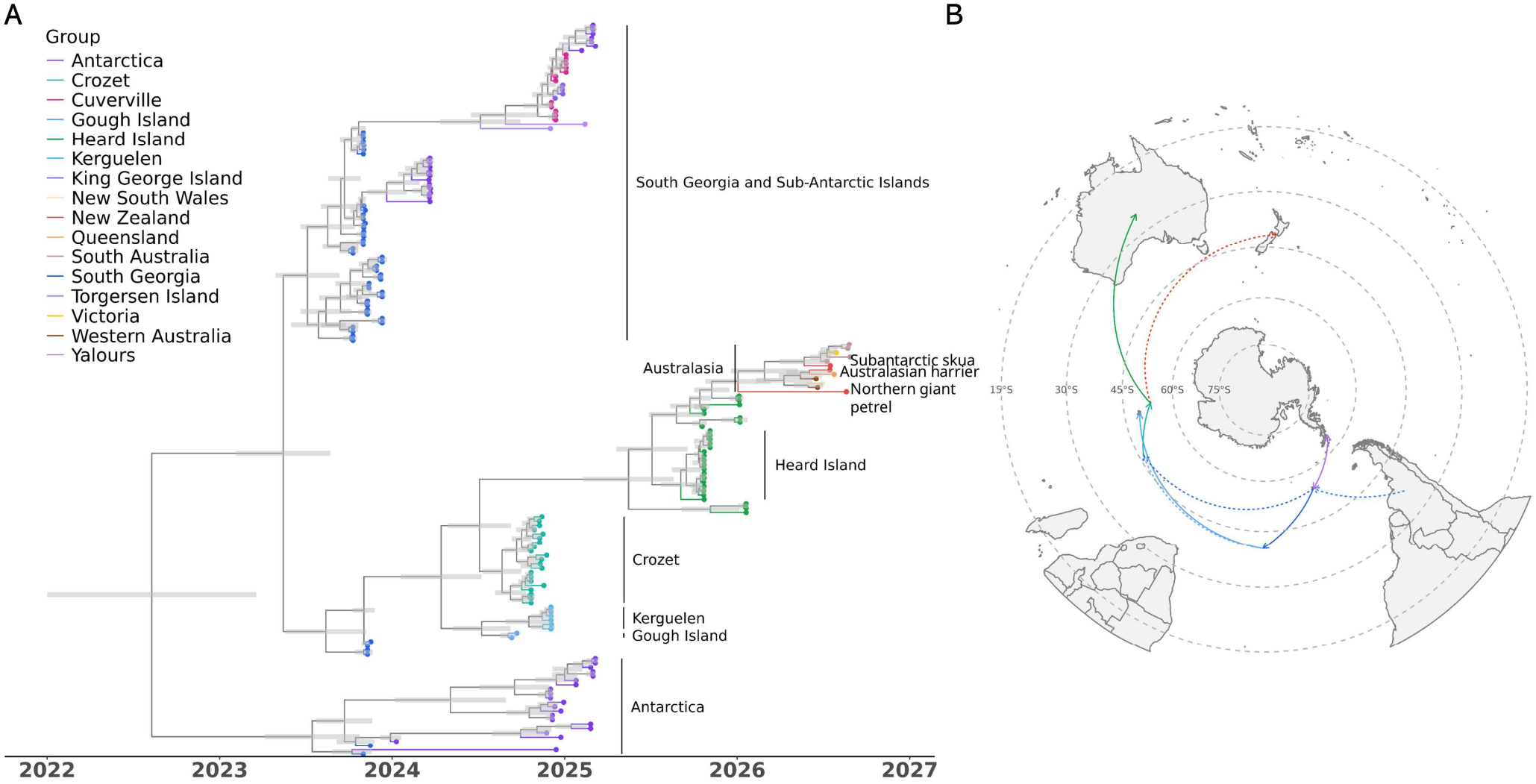
Phylogenetic placement and geographic context of the introduction of H5N1 HPAI clade 2.3.4.4b viruses into New Zealand. **(A)** Time-resolved Bayesian phylogenetic reconstruction of the HA gene showing the placement of New Zealand H5N1 HPAI viruses within the contemporary Southern Ocean lineage of clade 2.3.4.4b. New Zealand viruses are highlighted in red. **(B)** Geographic projection illustrating a hypothesized pathway of viral movement into New Zealand based on published records of H5N1 HPAI virus spread throughout the Southern Ocean region and the known ecology of migratory seabird hosts. Arrows are illustrative and do not represent transmission pathways inferred from formal phylogeographic reconstruction.

To investigate potential dietary sources of infection, avian DNA metabarcoding was performed on the Australasian harrier cloacal swab. Amplicon sequencing analysis identified a high abundance of red-billed gull (*Chroicocephalus novaehollandiae scopulinus*) mitochondrial COI sequences, indicating recent ingestion of red-billed gull tissue (Supplementary Table 2).

### Pathological findings and viral isolation

Complete postmortem and histopathological examinations were performed on the subantarctic skua and Australasian harrier. Histopathological examination of the northern giant petrel was not possible due to advanced autolysis.

On gross examination, the subantarctic skua was emaciated, with marked atrophy of pectoral musculature and an absence of visible subcutaneous and visceral fat deposits. Histological examination identified multifocal lesions within the central nervous system, including the ventral cerebrum, dorsomedial midbrain, and thalamus, and focally within the cerebellum were areas of malacia with moderate to large macrophage infiltrates (Figure 3A). Associated with these areas of malacia were scattered axonal spheroids and mild small vessel perivascular infiltrates of lymphocytes and plasma cells. The pancreas exhibited severe architectural disruption with extensive loss of exocrine pancreatic acini (Figure 3B). Pancreatic interstitial tissue was diffusely infiltrated by large numbers of lymphocytes, plasma cells and macrophages associated with fibrosis (Figure 3B). Remaining pancreatic exocrine acini showed variable hypertrophy and necrosis, and pancreatic islets were not identified within the sections examined. Multifocal protozoal sarcocysts were also present within skeletal muscle and were considered incidental findings (Supplementary Figure 1). Collectively, the encephalomyelitis and severe pancreatitis were considered consistent with pathological changes associated with HPAI infections.

**Figure 3.**
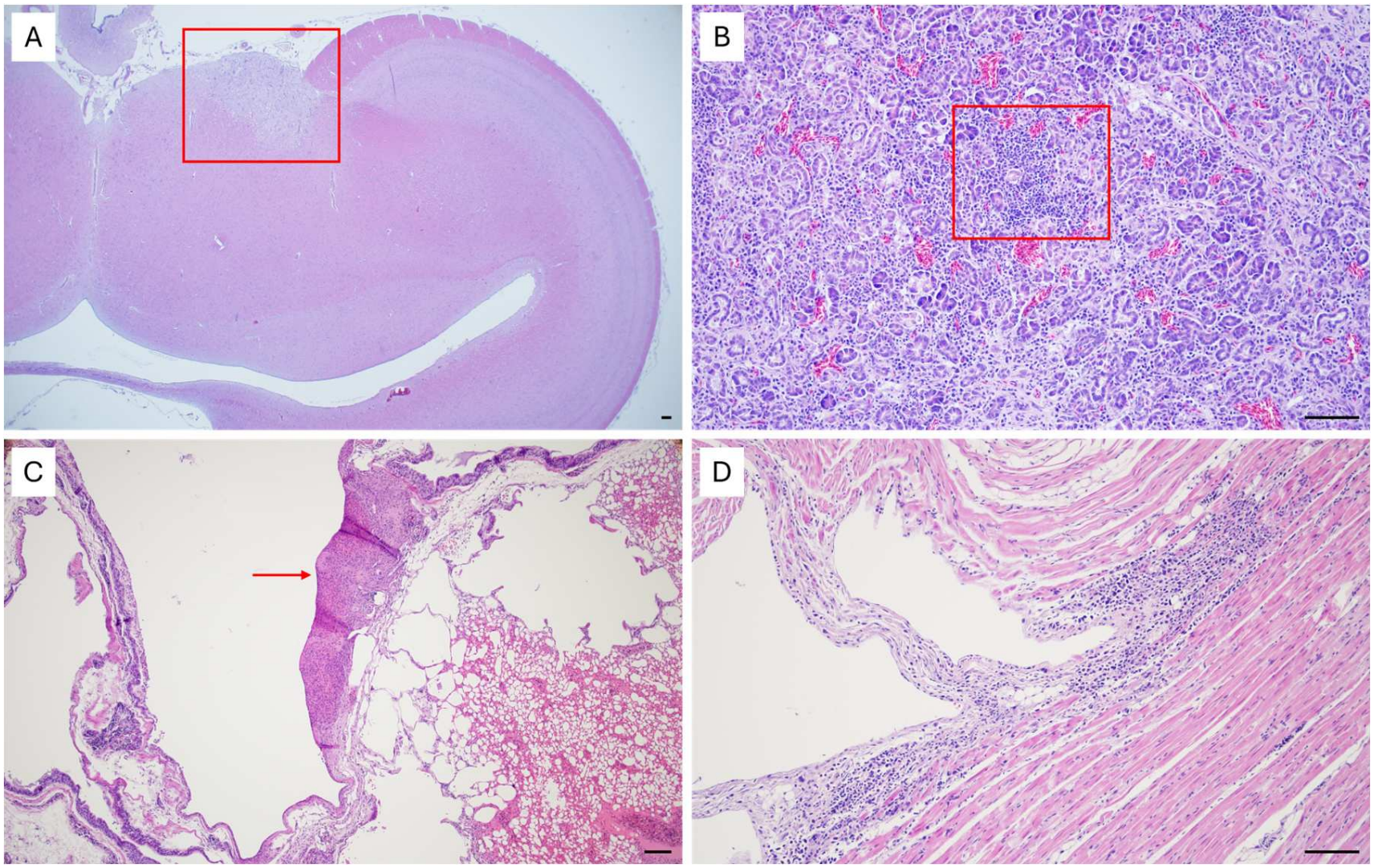
Histopathological lesions associated with H5N1 HPAI virus infection in the subantarctic skua and Australasian harrier. **(A)** Encephalitis with focal malacia and macrophage infiltration in the brain of the subantarctic skua (red box). **(B)** Severe pancreatitis in the subantarctic skua characterised by extensive exocrine acinar loss, fibrosis, and mixed mononuclear inflammatory cell infiltration (red box). **(C)** Parabronchial mucosal epithelial necrosis in the Australasian harrier with infiltration of heterophils and necrotic debris (red arrow). **(D)** Myocarditis in the Australasian harrier characterised by mononuclear inflammatory cell infiltrates, cardiomyocyte degradation, and necrosis. Images A-D stained with Haematoxylin and eosin. Brightfield images were captured on an Olympus BX43 microscope. Scale bar = 50 µm.

Infectious virus was successfully isolated from four of ten subantarctic skua samples, comprising kidney, small intestine, oropharyngeal swab, and cloacal swab specimens. Embryo mortality was first observed within 20 h post-inoculation in three of four positive samples during the first passage and within 48 h for all positive samples across both passages (Supplementary Table 3). Isolates were confirmed by haemagglutination assay, qRT-PCR, and whole genome sequencing. Allantoic fluid from virus-positive samples yielded influenza A qRT-PCR Cq values ranging from 7 to 11, and H5-specific qRT-PCR Cq values ranging from 11 to 14 (Supplementary Table 4). Whole genome sequencing identified all isolates as H5N1 HPAI clade 2.3.4.4b.

The Australasian harrier was submitted frozen and was in fair body condition following thawing. Histological interpretation was partially limited by autolysis, postmortem degeneration, and freeze-thaw artefact. Within the lungs, a focally extensive area of parabronchial mucosal epithelial necrosis was detected, with a dense surface adherent infiltrate of heterophils with degenerate inflammatory cells and necrotic debris (Figure 3C). Scattered multifocal epithelial cell apoptosis and necrosis was observed throughout the mucosa. The pancreas was extensively autolysed, however, multiple foci suspicious for acute pancreatic acinar necrosis were present. Within the brain, a focal area of suspected malacia was present in the cerebral white matter, with scattered axonal spheroids and adjacent scant perivascular lymphocytic and plasma cell infiltration. Throughout sections of the heart septum and the left and right ventricles, multifocal areas of moderate dense mononuclear cell infiltrates with scattered macrophages, associated cardiomyocyte degeneration, and necrosis were observed (Figure 3D). Similar inflammatory changes were also present within the endocardium of the right ventricle. These findings were interpreted as myocarditis and endocarditis consistent with lesions previously reported in birds of prey infected with HPAI.

Across both birds, the principal lesions involved the central nervous system, pancreas, and cardiovascular system, with additional respiratory tract involvement in the Australasian harrier. The findings observed in these cases are recognised pathological manifestations of HPAI infection in wild birds and support a diagnosis of systemic HPAI-associated disease.

## Discussion

New Zealand hosts nearly one quarter of the global seabird species during breeding, including numerous threatened and endemic populations, making the arrival of H5N1 HPAI clade 2.3.4.4b an important epidemiological event in the South Pacific ^48^. Although the arrival of H5N1 HPAI was anticipated, given the variant’s global expansion over several years, confirmation of the virus in New Zealand wildlife represented an important transition from preparedness planning to responding to a transboundary wildlife disease threat. Genomic characterisation identified relatively few amino acid substitutions of recognised biological significance. No established markers associated with mammalian adaptation, increased zoonotic risk, or neuraminidase inhibitor resistance were detected, and the overall genetic composition was consistent with contemporary avian H5N1 HPAI clade 2.3.4.4b genotype B3.2 viruses circulating elsewhere in the Southern Ocean. These findings suggest that the viruses detected in New Zealand do not possess distinct genomic features relative to closely related strains from the contemporary Southern Ocean lineage and provide an important baseline against which future viral evolution can be assessed.

Phylogenetic analyses indicate that all three detections belong to the contemporary Southern Ocean lineage of H5N1 HPAI clade 2.3.4.4b, closely related to viruses recently detected in Antarctica, subantarctic islands, and Australia. The absence of a distinct New Zealand cluster and the close genetic relationship between New Zealand, Australian, and subantarctic viruses suggest that the New Zealand detections likely represent recent incursions from the broader Southern Ocean transmission network rather than prolonged local circulation. These findings are consistent with hypotheses that long-distance movement of pelagic seabirds may have facilitated virus introduction into New Zealand ^21^. Several seabird species regularly move between Antarctic, subantarctic, Australian, and New Zealand ecosystems, creating ecological connectivity across vast oceanic distances. While the precise introduction pathway cannot be determined from the available data, the genomic data suggest that the New Zealand incursions are consistent with broader patterns of virus transmission observed throughout the Southern Ocean during 2026 ^17, 18^.

Reassortment between introduced HPAI viruses and geographically distinct local avian influenza gene pools has the potential to generate novel viral genotypes with altered epidemiological and biological characteristics ^49^. We found no evidence of reassortment between the introduced H5N1 viruses and endemic New Zealand avian influenza virus lineages. New Zealand hosts a distinct and geographically isolated diversity of low pathogenicity AIVs, several of which have demonstrated long-term lineage persistence over decades ^22, 23^. The assignment of New Zealand viruses to the Southern Ocean B3.2 genotype and the concordant placement of all individual gene segments within Southern Ocean phylogenetic lineages indicate that these viruses were introduced as intact HPAI genome constellations rather than reassortments generated following arrival in New Zealand. The available genomic data therefore support recent introduction events and provide no evidence that H5N1 HPAI clade 2.3.4.4b has reassorted with New Zealand AIV populations.

Histopathological findings from the subantarctic skua and the Australasian harrier were consistent with systemic H5N1 HPAI infection and mirrored lesions reported in wild birds affected elsewhere during the ongoing clade 2.3.4.4b panzootic ^50^. Both birds exhibited lesions involving organs commonly affected by H5N1 HPAI viruses, including the central nervous system and pancreas, while the Australasian harrier additionally showed marked myocardial and respiratory tract involvement. The encephalomyelitis, pancreatic necrosis, myocarditis, endocarditis, and respiratory epithelial necrosis observed in these cases are consistent with previously described pathological manifestations of H5N1 HPAI clade 2.3.4.4b infection in wild birds ^50, 51^. These findings indicate that the pathological presentation of H5N1 HPAI in these New Zealand species is broadly comparable to findings reported elsewhere and further support the conclusion that the H5N1 HPAI infections described here resulted in multisystemic disease.

The species involved in the first New Zealand detections provide additional insights into potential transmission pathways. Subantarctic skuas and northern giant petrels are highly mobile seabirds that regularly scavenge and interact with wildlife across broad marine ecosystems, placing them at elevated risk of exposure to H5N1 HPAI during long-distance movements. Notably, the subantarctic skua is a native breeding species in New Zealand and is considered particularly susceptible to H5N1 HPAI infection due to its scavenging and predatory behaviour. In contrast, the Australasian harrier is a widespread terrestrial scavenger that commonly feeds on carrion and diseased wildlife inland. Detection of H5N1 HPAI clade 2.3.4.4b in an Australasian harrier suggests that the virus was not confined to pelagic or coastal species following arrival in New Zealand, but had already crossed the marine-terrestrial ecological interface. Supporting a possible scavenger-mediated transmission pathway, avian DNA metabarcoding of the Australasian harrier cloacal swab identified abundant mitochondrial COI sequences derived from a red-billed gull, indicative of recent consumption of red-billed gull tissue. While dietary DNA detections are temporally constrained by relatively rapid digestive clearance and therefore likely represent recent feeding activity, they cannot identify the infection status of the prey item or directly establish a transmission event. As such, this finding should be interpreted as a biologically plausible lead regarding exposure pathways rather than conclusive evidence of infection source attribution. Nevertheless, this result is consistent with acquisition through scavenging or predation of an infected coastal bird. This observation highlights opportunities for transmission between Southern Ocean wildlife and widespread terrestrial scavengers, and emphasises the importance of surveillance across both coastal and inland ecosystems.

Surveillance for HPAI in New Zealand presents unique challenges due to the distribution of many seabird populations across remote coastlines, offshore islands, and subantarctic territories. These environments can make sample collection logistically complex and resource-intensive, particularly in areas with limited access. Effective surveillance plays a critical role in identifying patterns of disease occurrence, understanding the distribution and prevalence of infection, and assessing risks to New Zealand’s native wildlife and the poultry sector. Information generated through current HPAI surveillance activities supports evidence-based risk assessment, preparedness planning, and response decision-making. Given this, continued collaboration between government agencies, wildlife conservation organisations, local iwi, and laboratory networks will remain essential for maintaining a robust surveillance system and further strengthening New Zealand’s epidemiological understanding of HPAI.

Collectively, these findings provide the first evidence that the contemporary Southern Ocean lineage of H5N1 HPAI clade 2.3.4.4b has reached New Zealand. Together with recent detections from Antarctica, subantarctic islands, Heard Island, and Australia, these cases further demonstrate the continued expansion of the Southern Ocean H5N1 transmission network across connected Southern Hemisphere marine ecosystems. While current genomic data support recent introductions without evidence of reassortment with endemic New Zealand avian influenza viruses, continued surveillance and genomic characterisation will be critical for determining whether these detections represent isolated incursions or the early stages of sustained circulation within New Zealand wildlife populations.

## Conclusion

Our findings confirm the arrival of the contemporary Southern Ocean lineage of H5N1 HPAI clade 2.3.4.4b in New Zealand and establish a baseline for future genomic surveillance and epidemiological investigations. The close genetic relationship between New Zealand viruses and those detected elsewhere in the Southern Ocean highlights the importance of regional ecological connectivity in shaping virus spread. Continued surveillance and genomic characterisation will be critical for determining whether these detections represent isolated incursions or the beginning of sustained circulation within New Zealand wildlife populations.

## Data availability

Genome sequences have been deposited in GISAID under accessions EPI_ISL_20502286 (subantarctic skua), EPI_ISL_20505631 (Australasian harrier), and EPI_ISL_20541375 (northern giant petrel).

## Ethics statement

Samples were collected and submitted for diagnostic testing under the provisions of the New Zealand Biosecurity Act 1993. Virus isolation in specific-pathogen-free embryonated chicken eggs was conducted under Bioeconomy Science Institute Animal Ethics Committee approval number 2589.

## Acknowledgements

The authors gratefully acknowledge members of the public and the Department of Conservation who promptly reported sick and deceased birds to the Ministry for Primary Industries. We thank the wildlife veterinary hospitals and their staff for the care and management of affected birds. The authors also wish to thank Maree Joyce for performing qRT-PCR confirmation of the subantarctic skua viral isolates. We acknowledge the wider Diagnostics, Readiness and Surveillance Directorate, Biosecurity New Zealand, Ministry for Primary Industries, for providing the resources and support that enabled this work to be undertaken. Finally, the authors thank Rudi Bueno, Loren Bryant, and Dallas New for their critical review of the manuscript and constructive feedback.

