## Supplementary data for "First detections and genomic characterisation of H5N1 high pathogenicity avian influenza virus clade 2.3.4.4b in New Zealand wildlife"

**Supplementary Table 1 | Closest matching avian influenza genome segments identified by GISAID BLAST analysis.** For each New Zealand virus, the top matching sequence identified in GISAID is shown for each available gene segment together with pairwise nucleotide identity.

| Case | Gene | Top GISAID BLAST hit | Pairwise ID (%) |
| --- | --- | --- | --- |
| **Subantarctic skua** | PB2 | A/Greater Crested Tern/New South Wales/M26-11361-0010-S001/2026 | 99.8 |
| | PB1 | A/Giant Petrel/Queensland/P26-02543-0001-01/2026 | 99.8 |
| | PA | A/Greater Crested Tern/New South Wales/M26-12135_0001-S001/2026 | 99.6 |
| | HA | A/southern_elephant_seal/Heard_Island/HIMI-543/2025 | 99.5 |
| | NP | A/southern_elephant_seal/Heard_Island/HIMI-548/2026 | 99.8 |
| | NA | A/Giant Petrel/Queensland/P26-02543-0001-01/2026 | 99.9 |
| | MP | A/Giant Petrel/Queensland/P26-02543-0001-01/2026 | 99.9 |
| | NS | A/Greater Crested Tern/New South Wales/M26-12135_0001-S001/2026 | 99.7 |
| **Australasian harrier** | PB2 | A/southern_elephant_seal/Heard_Island/HIMI-564/2025 | 99.9 |
| | PB1 | A/southern_elephant_seal/Heard_Island/HIMI-564/2025 | 99.9 |
| | PA | A/southern_elephant_seal/Heard_Island/HIMI-571/2025 | 99.9 |
| | HA | A/southern_elephant_seal/Heard_Island/HIMI-564/2025 | 99.9 |
| | NP | A/brown_skua/Crozet/24P023412/2024 | 99.6 |
| | NA | A/southern_elephant_seal/Heard_Island/HIMI-564/2025 | 99.9 |
| | MP | A/king_penguin_scat/Heard_Island/HIMI-868/2026 | 99.9 |

| | | | |
|---|---|---|---|
| | NS | A/southern_elephant_seal/Heard_Island/HIMI-564/2025 | 99.6 |
| **Northern giant petrel** | HA | A/Silver Gull/Victoria/26-03105-0001/2026 | 99.0 |
| | NA | A/gentoo_penguin/Heard_Island/HIMI-620/2026 | 100 |

**Supplementary Table 2 | Top avian DNA metabarcoding cytochrome c oxidase subunit I (COI) sequence hits above 90% coverage and 30x mean depth following removal of *Circus approximans* reads.** Reads were screened against verified COI vouchers publicly available via the Barcode of Life Data Systems (BOLD) database. All four DNA metabarcoding replicates were derived from the same cloacal swab taken from the Australasian harrier that tested positive for H5N1 HPAI clade 2.3.4.4b.

| Barcode | BOLD ID | Species | Number of reads | Coverage (%) | Mean depth (x) |
|---|---|---|---|---|---|
| Rep. 1 | NZCOI002-08; NZCOI009-08; NZCOI010-08; NZCOI008-08; NZCOI005-08; NZCOI003-08; NZCOI004-08 | *Chroicocephalus novaehollandiae scopulinus* | 308; 306; 296; 288; 287; 193; 95 | 100; 100; 100; 100; 100; 100; 99.8 | 172.3; 167.6; 170.7; 156.9; 164.5; 90.8; 31.1 |
| | BROM552-07; BROM775-07; NCOI655-09 | *Chroicocephalus bulleri* | 295: 73; 94 | 100; 100; 99 | 175.3;44.8; 30.8 |
| | BWA044-06; GBAAP16073-25 | *Chroicocephalus* spp. | 523; 1018 | 99.9; 92.3 | 311.4; 518 |
| | BROMB501-07 | *Emberiza citrinella* | 70 | 97.7 | 30.9 |
| Rep. 2 | NZCOI002-08; NZCOI003-08; NZCOI005-08; NZCOI008-08; | *Chroicocephalus novaehollandiae scopulinus* | 168; 101; 186; 162; 140;156 | 100; 100; 100; 100; 100; 100 | 100.4; 47.4; 100.5; 96.0; 75.4; 89.1 |

| | | | | | |
|---|---|---|---|---|---|
| | NZCOI009-08; NZCOI010-08 | | | | |
| | BROM552-07 | *Chroicocephalus bulleri* | 132 | 100 | 77.01 |
| | BWA044-06; GBAAP16073-25 | *Chroicocephalus* spp. | 366; 559 | 99.9; 92.5 | 216.6; 285.04 |
| Rep. 3 | NZCOI002-08; NZCOI005-08; NZCOI008-08; NZCOI009-08 | *Chroicocephalus novaehollandiae scopulinus* | 63; 87; 65; 58 | 100; 100; 100; 100 | 35.4; 48.9; 36.3; 31.7 |
| | BROM552-07 | *Chroicocephalus bulleri* | 49 | 100 | 30.1 |
| | BWA044-06; GBAAP16073-25 | *Chroicocephalus* spp. | 103; 135 | 99.6; 92.1 | 59.6; 65.6 |
| Rep. 4 | GBAAP16073-25 | *Chroicocephalus* spp. | 61 | 90.7 | 28.9 |

**Supplementary Table 3 | Embryonated egg mortality rates and haemagglutination titres following virus isolation from subantarctic skua samples.** Mortality values represent the number of embryonated chicken eggs (n = 3) that died on each day post-inoculation. HA titres were measured from harvested allantoic fluid after each passage.

| | **Mortality Pass 1** | | | **Mortality Pass 2** | | | | |
|---|---|---|---|---|---|---|---|---|
| **Sample type** | **Day 1 (20hrs)** | **Day 2** | **Day 3** | **Day 1 (20hrs)** | **Day 2** | **Day 3** | **HA titre Pass 1** | **HA titre Pass 2** |
| Kidney | 1 | 2 | - | 2 | 1 | - | 64 | 64 |
| Small intestine | 1 | 2 | - | 3 | - | - | 64 | 512 |
| Oropharyngeal swab | 0 | 1 | 1 | 1 | 2 | - | >4096 | 3072 |
| Cloacal swab | 2 | 1 | - | 2 | 1 | - | 144 | 32 |
| Controls | 0 | 0 | 0 | 0 | 0 | 0 | <2 | <2 |

**Supplementary Table 4 | Influenza A and H5-specific real-time reverse transcription PCR (qRT-PCR) results for the successfully isolated H5N1 high pathogenicity avian influenza (HPAI) clade 2.3.4.4b viruses from subantarctic skua samples.**

| | **Homogenate** | | **Allantoic fluid - Pass 2** | |
| --- | --- | --- | --- | --- |
| **Sample type** | **Influenza A Cq** | **H5-specific Cq** | **Influenza A Cq** | **H5-specific Cq** |
| Kidney | 21.74 | 24.54 | 9.36 | 12.59 |
| Small intestine | 22.24 | 25.36 | 7.74 | 12.04 |
| Oropharyngeal swab | 31.71 | 34.8 | 9.22 | 11.75 |
| Cloacal swab | 29.71 | 33.61 | 10.23 | 13.34 |

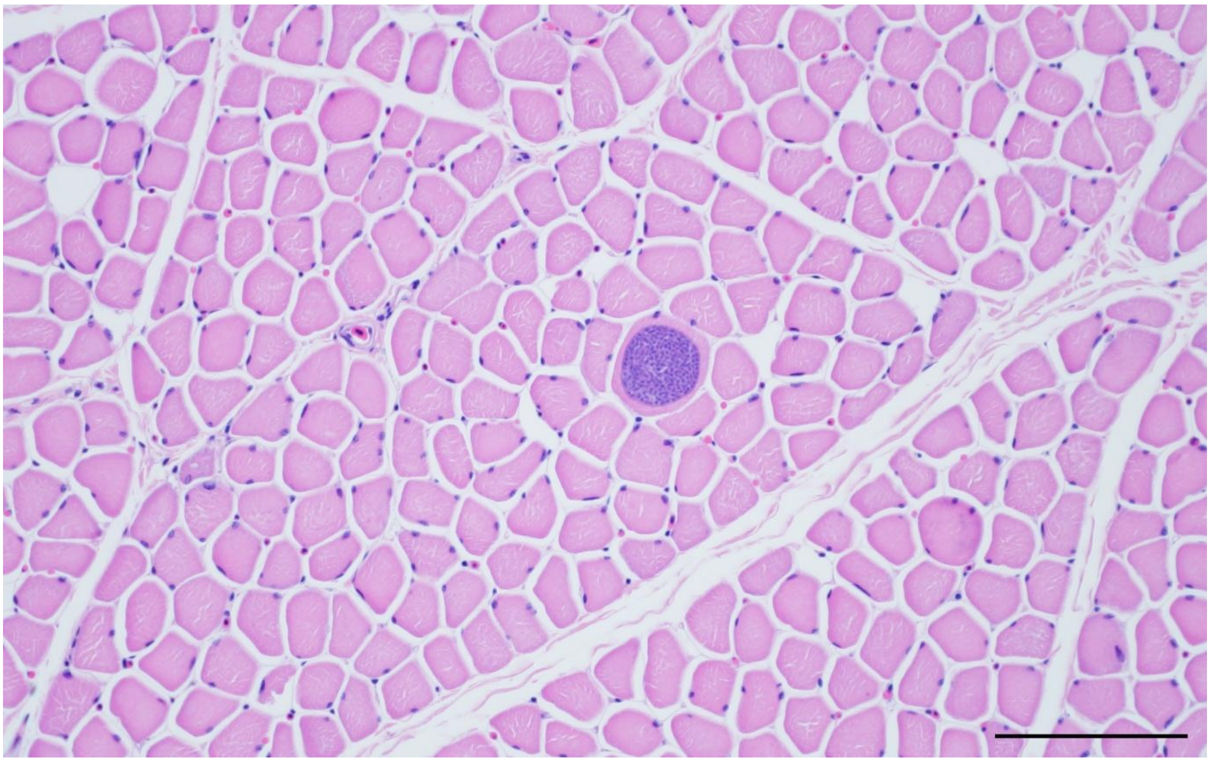

**Supplementary Figure 1 | Example protozoal sarcocyst detected in the skeletal muscle of the subantarctic skua.** Section stained with Haematoxylin and eosin. Brightfield image was captured on an Olympus BX43 microscope. Scale bar = 50 µm.
